# Sub-gram head-mounted multiphoton microscope for freely moving mice

**DOI:** 10.64898/2026.12.22.776090

**Authors:** Alexandr Klioutchnikov, Juergen Sawinski, Damian J. Wallace, Diba Borgmann, Jason N. D. Kerr

**Affiliations:** Department of Behavior and Brain Organization, Max Planck Institute for Neurobiology of Behavior - caesar, 53175, Bonn, Germany

## Abstract

Head-mounted miniature multiphoton microscopes are designed for capturing cellular and sub-cellular activity in freely-moving animals during self-determined behavior, enabling activity measurements over weeks from the same neurons as behavior develops. Currently, head-mounted multi-photon microscopes are sufficiently compact to be carried by mice, yet, to extend this capability to include a range of on-board high-resolution sensors, for example eye tracking cameras, further miniaturization is required. Here, we used optical simulation and high-resolution 3D printing to produce lattice-like cavities reducing weight of each of the mechanical, optical and electronic sub-systems of the microscope while retaining structural stability. This resulted in a sub-gram system, capable of large field-of-view, high signal-to-noise ratio calcium imaging in freely-behaving mice.

## 1. Introduction

Over the past decade, head-mounted miniature multiphoton microscopes have enabled imaging of activity in populations of cortical neurons, with single-cell resolution, in freely moving animals [1–7]. A key advantage of head-mounted imaging is the ability to relate neuronal activity to the fine structure of freely expressed behavior, while interfering with animal’s movements as little as possible. Although head-mounted devices can encumber behavior, adult mice have been shown to tolerate a device mass of 2.5 g over a short 10-minute imaging period [8], and while counterweight systems can compensate for the weight of the microscope [9], its inertia still limits natural acceleration and rotation of the head [10]. Further reductions in device size and mass would facilitate head-mounted multiphoton imaging in multiple cortical regions [11,12], extend its use to smaller model species [12,13], and allow animals to carry additional equipment [14,15], such as onboard cameras [16] and other tracking approaches [17].

For head-mounted microscopes to take full advantage of the imaging depth and optical sectioning afforded by multiphoton excitation while achieving diffraction-limited performance across a large field of view (FOV), a compound optical system and objective lens are required [8]. Deep imaging requires a long working distance (>1 mm) and optics that transmit excitation wavelengths up to 1300 nm [5], while achieving a high signal-to-noise ratio (SNR) requires efficient fluorescence collection and detection through a high collection numerical aperture (NAc) and a lightweight onboard detection system [18]. Each of these requirements adds to the mass of the microscope. Recent advances in metalenses have enabled multiphoton microscopes with a mass approaching 1 g [19], but current implementations exhibit high losses in the fluorescence detection path, reducing SNR, and have a smaller FOV (approximately 350 µm × 330 µm) than microscopes based on conventional optics. Some compact designs use coherent fiber bundles to move active scanning off the microscope [20–22], but forgo a non-descanned detection path, reducing SNR and limiting imaging depth [23,24]. Others use a piezoelectric element to scan an optical fiber [25–27], simplifying the optical layout and substantially reducing mass, although at the cost of frame rate, FOV, or resolution compared with systems that use microelectromechanical systems (MEMS) scanners [3,28].

Here, we designed a miniature multiphoton microscope with a total mass of less than 1 g by selecting lightweight components and incorporating a lattice-like arrangement of cavities into the chassis to reduce its mass while maintaining structural stability. By combining optical simulations with high-resolution 3D printing of the chassis [29–33], we achieved diffraction-limited performance across a large FOV and sufficient SNR to image neuronal activity in freely behaving mice. The low mass of the microscope will extend head-mounted imaging to smaller model animals [12,13] and facilitate experiments that involve imaging across multiple cortical regions [11,12] or carrying additional equipment, such as head-mounted cameras [15,17].

## 2. Methods

### Animal protocol

All animal experiments were conducted in accordance with the animal welfare guidelines of the Max Planck Society and with animal experimentation approval granted by the Landesamt für Natur, Umwelt und Verbraucherschutz Nordrhein-Westfalen, Germany (protocol number 84-02.04.2020.A403).

Experimental animals were 3 male wild type C57Bl/6 mice (*Mus musculus*) obtained from Charles River, Germany. The mice were housed in a specific-pathogen-free temperature- (21±1°) and humidity-controlled (>45%) facility on a 12 h light–dark cycle with food and water available ad libitum. Mice were group-housed until surgery and singly housed afterwards. At the start of the experiment the mice were between 26 and 31 g (mean 28 g).

### Surgical procedures for fluorescent labelling of neurons with jGCaMP8s

Mice were injected with AAV1-syn-jGCaMP8s-WPRE (pGP-AAV-syn-jGCaMP8s-WPRE was a gift from GENIE Project; Addgene viral prep # 162374-AAV1) [34]. Prior to surgery, all instruments, including the glass injection capillary, were sterilized by either autoclaving or heat sterilization. Animals were anesthetized with an intraperitoneal injection of a three component anesthetic cocktail (FMX) consisting of fentanyl (50 µg/kg, Hameln pharma plus GmbH, Hameln, Germany), midazolam (5 mg/kg, Hameln pharma plus GmbH, Hameln, Germany) and xylazine (10 mg/kg, WDT, Garbsen, Germany). Body temperature was maintained at 37–37.5 °C with a heating pad and heater controller (FHC, ME, USA). Animal status and depth of anesthesia was monitored approx. every 15–30 min, and anesthesia maintained throughout with supplementary doses of 30–80% of the above anesthetic combination given as necessary in order to maintain absence of withdrawal and corneal reflexes. The animals were then placed in a stereotaxic apparatus, the hair on the scalp removed and the skin cleaned with 70% ethanol. The right parietal bone was exposed and a burrhole drilled (approx. 500 µm diam.) at 2.1 mm posterior and 1.4 mm lateral relative to bregma over the posterior parietal cortex (PPC). A small slit was made in the dura underlying the burrhole, and a glass injection capillary with a beveled tip containing a high titer solution of AAV1/2 coding for jGCaMP8s was advanced into the cortex. The pipette was angled at 28–31° relative to horizontal and was advanced posteriorly along a trajectory parallel with the saggital suture. Three virus injections were made targeted to depths of approx. 450, 320 and 200 µm (tangential to cortical surface) each 200 µL in volume. In all cases there was a 5 minute delay between the end of the virus injection and moving the pipette to either the next injection location or withdrawing the pipette from the cortex. After withdrawing the pipette, the craniotomy covered with medical silicone (KwikSil, WPI, FL, USA) and the skin sutured closed using 5/0 vicryl sutures (Ethicon, NJ, USA). Approximately 30 minutes prior to the completion of the procedure the animals were administered buprenorphine (30 µg/kg, Bayer, Leverkusen, Germany) and carprofen (5 mg/kg, Zoetis, NJ, USA) for post-operative analgesia, and after the completion of the procedure a cocktail of antagonists to the anesthetic drugs (anti-3K) consisting of naloxone (11.2 mg/kg, Ratiopharm, Ulm, Germany), flumazenil (0.5 mg/kg, Hikma, Amman Jordan) and atipamezole (10 mg/kg, Orion Pharma, Hamburg, Germany).

### Surgical procedures and imaging in freely moving animals

All surgical instruments and solutions used were autoclaved prior to commencement of the procedures described below. Three to five weeks after the surgery to label neurons with jGCaMP8s, animals were anaesthetized with the FMX cocktail described above, and body temperature maintained at 37–37.5°C. Animal status and depth of anaesthesia monitoring procedures were as described in the section on labelling neurons with jGCaMP8s. Anesthesia was maintained with supplementary doses of 30–80% of the FMX solution. The hair on the dorsal aspect of the skull was removed and the skin cleaned with 70% ethanol. A midline incision in the skin over the parietal bones was made, the skin retracted and galea removed to expose the parietal bones, including the site of the previous burrhole. The exposed bone was then cleaned with hydrogen peroxide solution (3% by volume in sterile saline) and thoroughly washed with sterile saline. The bone was then mechanically roughened prior to application of a layer of dental adhesive (Optibond, Kerr, CA, USA). A custom-made headplate, with a central circular aperture measuring 3.3 mm in diameter, was then fixed to the skull over the Optibond layer with dental composite (Charisma, Kulzer GmbH, Hanau, Germany). The central aperture was placed such that the burrhole from the previous surgery was located approximately centrally in the medial-lateral axis and near the anterior edge of the aperture. The skin incision was then closed firmly around the headplate using 5/0 vicryl sutures (Ethicon, NJ, USA). A circular craniotomy with a diameter of approx. 3 mm was then opened in the center of the headplate aperture, including at the anterior margin of the site of the previous craniotomy. The dura was removed and the cranial window closed using a pre-formed plug and coverslip (circular, 5 mm diam., 100 µm thickness, CS-5R-0, Warner Instruments Holliston, MA, USA; plug 300 µm tall glass cylinder fixed to the coverslip using UV curing optical glue (Norland Optical adhesive No. 68, Edmund Optics, Mainz Germany)), which was secured to the base of the headplate using transparent biocompatible silicone (KwikSil, WPI, FL, USA). The plug was designed to approximately match the gap between the surface on which the coverslip rested and the bottom of the bone, including the thickness of the headplate and the adhesives used to fix it to the skull. The cranial window was protected using a plastic 3D-printed cap which was secured in place on the headplate using fastening screw. Post-operative analgesia and anesthetic antagonist solution composition, dose and administration were the same as described above in the procedure for labelling of neurons with jGCaMP8s.

The head-plate consisted of 1 mm thick milled titanium piece, forming the walls of the head-plate chamber and the stalk for holding it, with a central recess (5.3 mm diameter with a central aperture measuring 3.3 mm in diameter).

### Behavioral experiments and animal handling

Prior to behavioral training water and food intake were continuously monitored for 4 days in single housed mice. Animals were then water restricted to 50% of ad libitum intake, with unrestricted access to food on a 5 days on/2 days off restriction paradigm. Mice were allowed to explore an arena (70 cm × 40 cm), containing 2 cubic platforms of different height (10 cm for platform 1, 15 cm for platform 2) and were encouraged to cross between the platform using a reward consisting of 35 microliters of a mixed meal solution (Fresubin, Fresenius Kabi 2 kcal Vanilla 1:1 diluted in drinking water) delivered on platform 2. To acclimatize animals to the imaging setup, a dummy microscope was attached to the headplate implant during training sessions.

### Imaging and behavioral testing

During imaging sessions, the mice were allowed to freely explore the arena at all times while carrying the ultralightweight miniature microscope. Imaging sessions were recorded using an overhead camera (acA1300-200um, Basler, Ahrensburg, Germany) at 140 Hz and the animal’s behavior was manually annotated on a frame-by frame basis and divided into “ground” for frames with the animal on the arena floor, “platform” for frames with the animal on either platform and “jump” for frames with the animal crossing between the platforms.

### Microscope counter-weight and environmental lighting

A counterweight system based on a cantilever design was used to compensate for the weight of the system. The amount of compensation was adjusted to have the entire system floating in air without external forces. The environment was illuminated with LED strips synchronized with imaging, such that all environment light was emitted outside the 70% imaging fill fraction time, at turn around on each line.

### Miniature microscope optical configuration, prototype production and laser setup

The optical system of the microscope is based on the mini2P objective lens (Zong 2022) (D3X-45P1, Thorlabs, NJ, USA) and doublet composed of two identical plano-convex lenses (ø3 mm, (#67-444, NIR II, Edmund Optics, NJ, USA). The MEMS scanner was either a 1.2 mm diameter model (A9M12.3-1200AL-FLEX16.1-BFTP, Mirrorcle, CA, USA), featuring ±6.7 mechanical degrees of scanning range and 2.8 kHz scanning frequency or a 1.0 mm diameter model (A7M10.2-1000AL -LCC20-C2TP, Mirrorcle, CA, USA), featuring ±4.5 mechanical degrees of scanning range and 4.0 kHz scanning frequency operated at 30° angle of incidence. A dichroic mirror (T875spxrxt, AHF Analysentechnik AG, Tübingen, Germany) was used to separate the excitation beam path and the emitted fluorescence. A custom condenser lens with an effective focal length of 5 mm was used (Throl GmbH, Wetzlar, Germany) followed by a custom infrared filter (KP700, Optics Balzers Jena GmbH, Jena, Germany). We used a silicon photomultiplier (S13360-2050PE, Hamamatsu, Hamamatsu City, Japan) as on-board detector mounted on the microscope. An electrically tunable lens was used to enable imaging depth adjustment over a 200 µm axial range (Packaged TLens® Silver IRSM – PIF.15.P01, PoLight ASA, Skoppum, Norway). The full optical system of the miniature microscope is shown in Fig. 1b, c and its various parameters were optimized using OpticStudio 14.2 (Zemax Europe, Bedford, UK). A 2 mm diameter achromatic lens (#84-128, NIR II, Edmund Optics, NJ, USA) was used for collimation of the laser beam after the hollow core fiber (HC-920-PM, NKT Photonics A/S, Birkerød, Denmark).

**Fig. 1.**
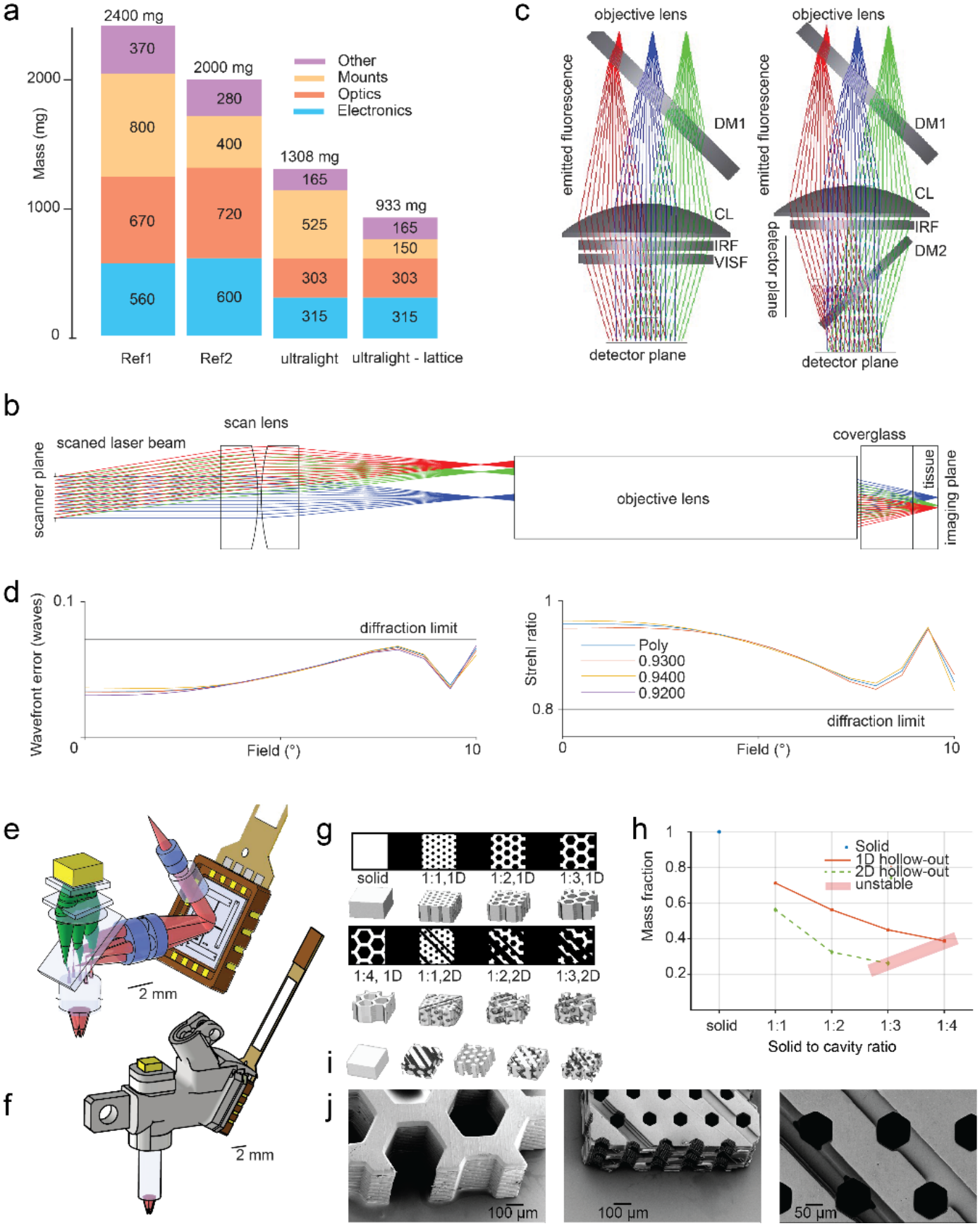
Optical simulation and lattice structures enabled ultralight high-performance miniature two photon microscope design. **a**, Bar-plot of weight distribution of sub-systems in two recently published multiphoton miniature microscopes and the design presented in the current work, from left to right: mini2p (total mass of 2.4 g), 3P-based microscope (total mass of 2.0 g), the current work design (total mass of 1.31 g) and current work design with lattice structure (total mass of 0.933 g). **b**, Unfolded Zemax simulation of a scan system compatible with the mini2p family of objective lenses. The scan lens doublet has been optimized for minimal wavefront error over the entire FOV. **c**, Zemax simulation of the emitted fluorescence detection with realistic geometry fitting the mini2p family of objective lenses. On the left, a design featuring 1 channel detection, on the right, a design with a dichroic mirror splitting the beam path into two colors for two channel detection system. The condenser lens parameters and position have been optimized to contain the rays of emitted fluorescence within the size of the detector (2 mm). DM: dichroic mirror, CL: condenser lens, IRF: infrared filter, VISF: emission filter. **d**, Optical simulation of the wavefront error (left) and Strehl ratio (right) as function of the field (in optical degrees at scanner). **e**, 3D rendering of the complete optical system and the excitation beam scanned at extreme scanner positions and emitted fluorescence collected from extreme parts of the FOV into 1 channel detection system. The objective lens has been shortened for display purpose. **f**, 3D rendering of the complete microscope including the MEMS scanner package, its connectorized flexible PCB, the microscope printed body and the complete objective lens. **g**, Binary bitmap cross-sections and below corresponding 3D rendering of lattice-like cavities with increasing air filling ratio, hollowing out from one or two directions. **h**, Mass of 1 mm^3^ blocks of printed material with different solid to cavity characteristic length ratio, normalized by the mass of a fully solid block of printed material. The red overlay indicates parameter range, where structural integrity is compromised in 3D printed parts. **i**, CAD rendering using the selected parameters of 1:2 solid to cavity ratio with two-dimensional hollowout, from left to right: full solid, hollowed-out structure from side, hollowed-out structure from top, combined cavity structure, and, remaining material block. **j**, Electron microscopy of 1:3, 1D hollowed-out benchmark block (left) and 1:2, 2D cut benchmark block (center and right).

The production of the prototype and of the weight benchmark materials was done with a high-resolution stereo-lithography printer (microArch S230, BMF Precision, Inc., MA, USA) using a black resign (HTL - Carbon black Resin, BMF Precision, Inc., MA, USA). CAD design was made with Inventor (Autodesk GmbH, München, Germany). The assembly was done with a UV-curing glue (NOA068, Thorlabs, NJ, USA).

For excitation, we used a tunable femtosecond laser (Mai Tai, MKS Intruments, Inc., CA, USA). We used a Pockels’ cell (350-80LA, POLYTEC GmbH, Berlin, Germany) for fast power modulation and a faraday isolator (FI, Thorlabs, NJ, USA) for stability of the laser pulses. To compensate for the group dispersion delay of ∼2 m of hollow core fiber we used glass rods (SF57-R10-100-NIR, PHOTONIK PTE LTD, Singapore, Singapore). A total of 40 cm of SF57 glass was used. The beam was coupled into the fiber using an achromatic coupling lens (AC050-010-C-ML, Thorlabs, NJ, USA).

Scanimage [35] software and a data acquisition and control board (ScanImage®2023.1.0 premium, vDAQ, MBF Bioscience, VT, USA) was used to control the microscope and acquire the data. Imaging parameters were 256 * 256 pixels, 40 frames per second. The MEMS scanner was operated at 5.6 kHz and 2 ms flyback time.

### Extraction of fluorescence signal

Regions of interest (ROIs) have been manually labelled using a custom Matlab (Mathworks, Inc., MA, USA) graphical user interface. The fluorescence signal was calculated for ROIs by averaging pixel values per frame and ROI. ΔF/F0 metric has been calculated using a baseline fluorescence *F*_0_, defined as the mean of the lowest 20% of fluorescence values within a window of maximally 200 s around the current frame (if not truncated by beginning or end of the file) after applying a Gaussian filter with a standard deviation of 250 ms. Signal to noise ratio (SNR) metric was calculated following a previously used method [8,36], by statistically defining the baseline and transients or active state, for each ROI, then defining the signal as the mean amplitude over all 90th percentiles of transients and noise as mean of differences during baseline periods.

## 3. Results

### Optical simulation enabled minimal-burden high-performance miniature two photon microscope

We first quantified the weight distribution of all microscope components from two recently published systems (Fig. 1a). The mini2p system [8] features compact lightweight optics, at the cost of working distance and collection efficiency (NAc ≈ 0.5) and its mechanical system comprises a robust casing and multiple assembly facilitating features at the cost of additional weight (Fig. 1a). The miniature 3-photon excitation based system [18] (mini3p) was optimized for deep imaging with the optics designed for long working distances (> 1.5 mm) and high collection efficiency (NAc ≈ 0.9) but are larger and heavier. We next combined the weight-efficient components and design decisions from both microscopes: the mini2p objective lens and the mini3p scan lens and detection system (Fig. 1b, c). We then optimized the detection system lens curvature and distances for maximal collection efficiency over the full FOV of the mini2p objective lens (Fig. 1c). We reoptimized the mini3p scan lens, made of two off-the-shelf plano-convex lenses (lens system between the scanner and the objective lens, Fig. 1b) for imaging with the mini2p objective lens using OpticStudio and achieved simulated diffraction-limited imaging over the entire FOV achievable with the available scanners and the mini2p objective lens (±10 optical degrees, minimal polychromatic Strehl ratio 0.84, wavelength range of 920–940 nm, Fig. 1d). The resulting optical system, comprising a scanner, a collimation lens and a dichroic mirror combining both excitation and collection paths, is illustrated in Fig. 1e and a computer aided design (CAD) of the complete microscope is rendered in Fig. 1f. Upon optimizing the optical pathways to maximize resolution, we next worked on reducing the weight mounting and microscope chassis while still maintaining optical cohesiveness as well as microscope integrity.

### Lattice-like cavities reduce the mass of mechanical mounts

We next limited the maximal thickness of material in the mechanical mounts to 0.5 mm reducing the mass to 525 mg and the total microscope mass to 1310 mg. Many of the microscope components are rigid and robust (e.g. ceramic package for the MEMS scanner and glass for optics) and do not require additional mechanical stabilization, but do require high-precision positioning and alignment within the microscope for optimal optical performance. To reduce the mass of the mechanical system we next designed subtractive “honey-comb” lightening patterns over one or two axes of the mechanical mounts (Fig. 1g). We changed the lightening-pattern to material ratio for one- or two-directional lattice-like cavities within a manufacturable range and measured the density of resulting parts, normalized by the solid version of the part (Fig. 1h). The clear optimal setting was 1:2 solid to void ratio with a two dimensional array of honey-comb-like cavities, featuring 28.5% of the original material density (Fig. 1i shows the material removed by hollowing out from each direction and a rendering of the leftover material). As many of the microscope structures feature fine cavities, high aspect ratio patterns and other challenges, we visually verified the quality of the printed material using scanning electron microscopy to confirm reliable manufacturing (Fig. 1j). From this approach we could limit the mass of the microscope chassis to ∼28.5% compared to its solid counterpart. With this reduced density, we next assembled the microscope and measured both the optical properties and stability.

### Microscope characterization and application to imaging of cortical neurons

We subsequently used the chosen lattice parameters on the CAD model of the microscope (Fig. 1f), printed the corresponding chassis parts (Fig. 2a,b) and assembled the complete microscope (Fig. 2c). The final mass of the completely functional microscope, including optics, chassis, MEMS scanner with circuit and connector, on-board detection system, light shielding layer and various assembling glues was 0.933 g (Fig. 2d). A supplementary aluminum foil (additional 30 mg) was later wrapped around the detection system for shielding from environment optical noise. We used 0.5 µm fluorescent beads to characterize the point spread function (PSF) of the microscope and measured a lateral and axial resolution of 1.30±0.09 µm and 17.15±1.44 µm respectively (Fig. 2e). We next applied the resulting microscope to imaging calcium activity in the superficial layers of the posterior parietal cortex (PPC) in freely moving mice (Fig. 2f) [9,37].

**Fig. 2.**
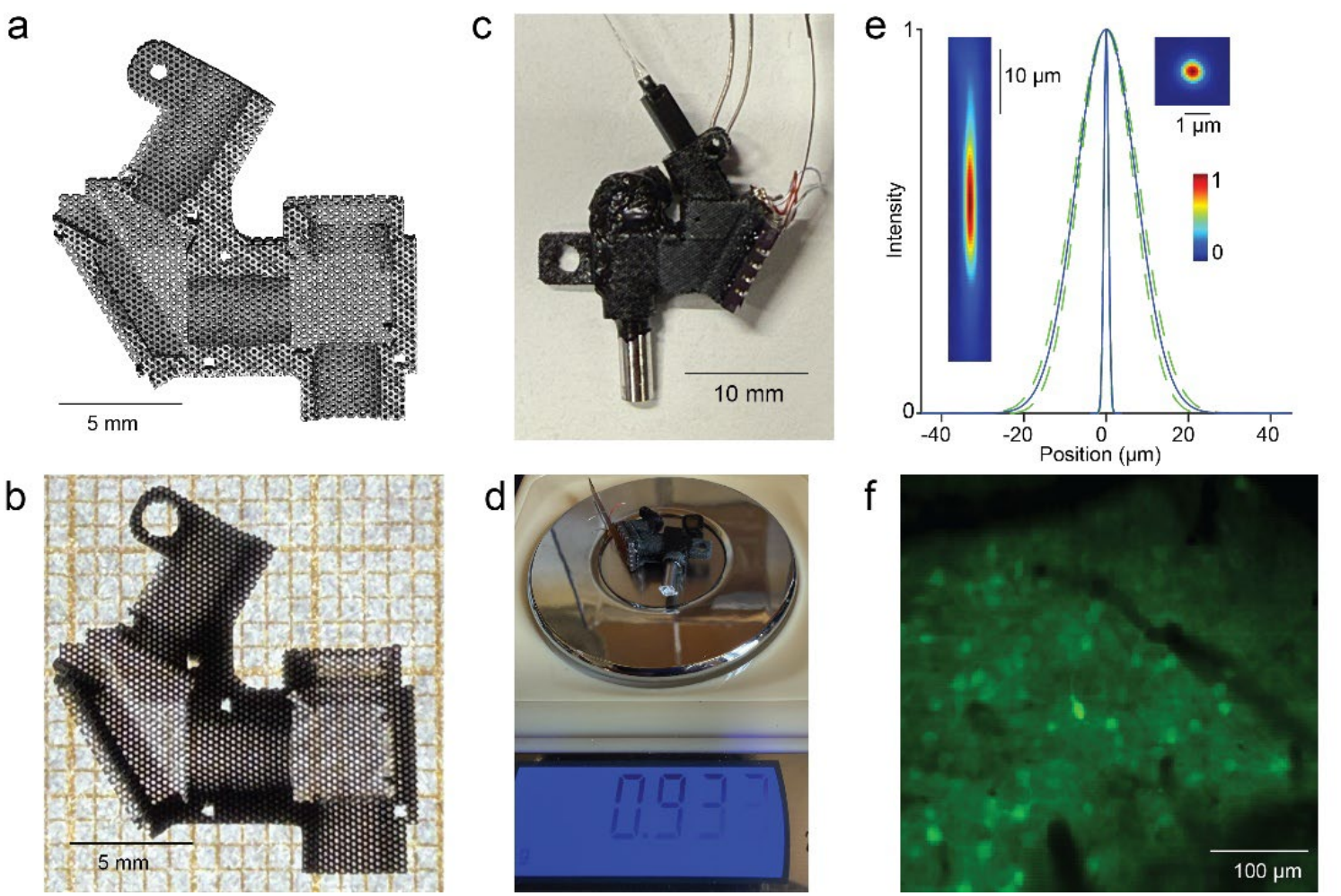
Characterization of a prototype of the sub-1 gram multiphoton microscope. **a**, 3D rendering of a CAD simulation of the lattice-structured half-microscope body. **b**, A photograph on a scaled paper background of a 3D printed microscope half-body with lattice-like cavities. The complementary half to panel c has been photographed. **c**, A photograph of the fully assembled and functional prototype with the laser-delivering hollow-core fiber collimation module installed in the microscope. **d**, A photograph of the prototype from panel **c** being weighted with the reading of 0.933 g. Note the fiber input is not installed and the on-board detector cables are not yet connected–only the corresponding parts have been included into the measurement. **e**, Point-spread-function measurements of the microscope. Axial and lateral profiles are shown, as well as average side view and the average cross-section on the maximal intensity plane. The measurement has been done on n = 23 beads distributed across the field of view. Both profiles share the same scale. The narrow profile is lateral and the wide is axial. **f**, A representative example of an average image (5000 frames) of a field of view during imaging in a posterior parietal cortex of a freely-moving mouse.

### Calcium imaging of neuronal activity in the PPC

We first measured population activity from layer 2/3 of the PPC by expressing a genetically encoded calcium indicator (AAV-based vector GCaMP8s, N = 3 mice) in mice spontaneously exploring an arena containing two cube-like platforms (Visualization 1). From these recordings we quantified the number of imaged neurons per field-of-view, the signal to noise ratio for each neuron and the laser power used to image each FOV (N = 8 recordings, N = 3 animals). As this microscope uses 2-photon based excitation, the imaging depth in all datasets was between 150 and 250 µm. Each FOV had 166.9 ± 67.3 identified neurons (mean ± STD), the SNR was 13.86 ± 2.38 (mean ± STD) and the laser power 10.5 ± 3.05 mW (mean ± STD, Fig. 3a). To measure the stability of the recordings we analyzed behavioral periods where the animals were exploring a spontaneously transitioning between the platforms (Visualization1). We manually annotated the behavioral data synchronized with the imaging data (Visualization 2) (Fig. 3b, c). Each imaging frame was attributed a behavior in three categories: “Ground” when the animal was occupying the floor level, “Platform” when the animal was occupying any platform and “Jump” when the animal transitioning between the platforms. For each frame the magnitude of motion correction required to align the frame to a common template was 2.59 ± 2.09 µm, 2.47 ± 2.08 µm and 4.30 ± 3.39 µm (mean ± STD, “Ground”, “Platform” and “Jump” respectively, Fig. 3d, ranksum test, all pairwise p-values ≪0.001, from 64195, 35805 and 1211 samples for “Ground”, “Platform” and “Jump” respectively). While all distributions were significantly different during 3D-climbing behavior (“Platform”) the microscope kept a similar level of stability (4.5% less average image correction compared with “Ground”) and the largest observed difference when the animals were jumping is 66% more on average, approximately half a neuronal cell body diameter and well within the correction range of the motion correction algorithm used. Together this data suggests that the ultralight lattice microscope enables stable calcium imaging in cortical neuronal populations of freely-moving mice with cellular resolution under various behaviors including vigorous jumps and climbing.

**Fig. 3.**
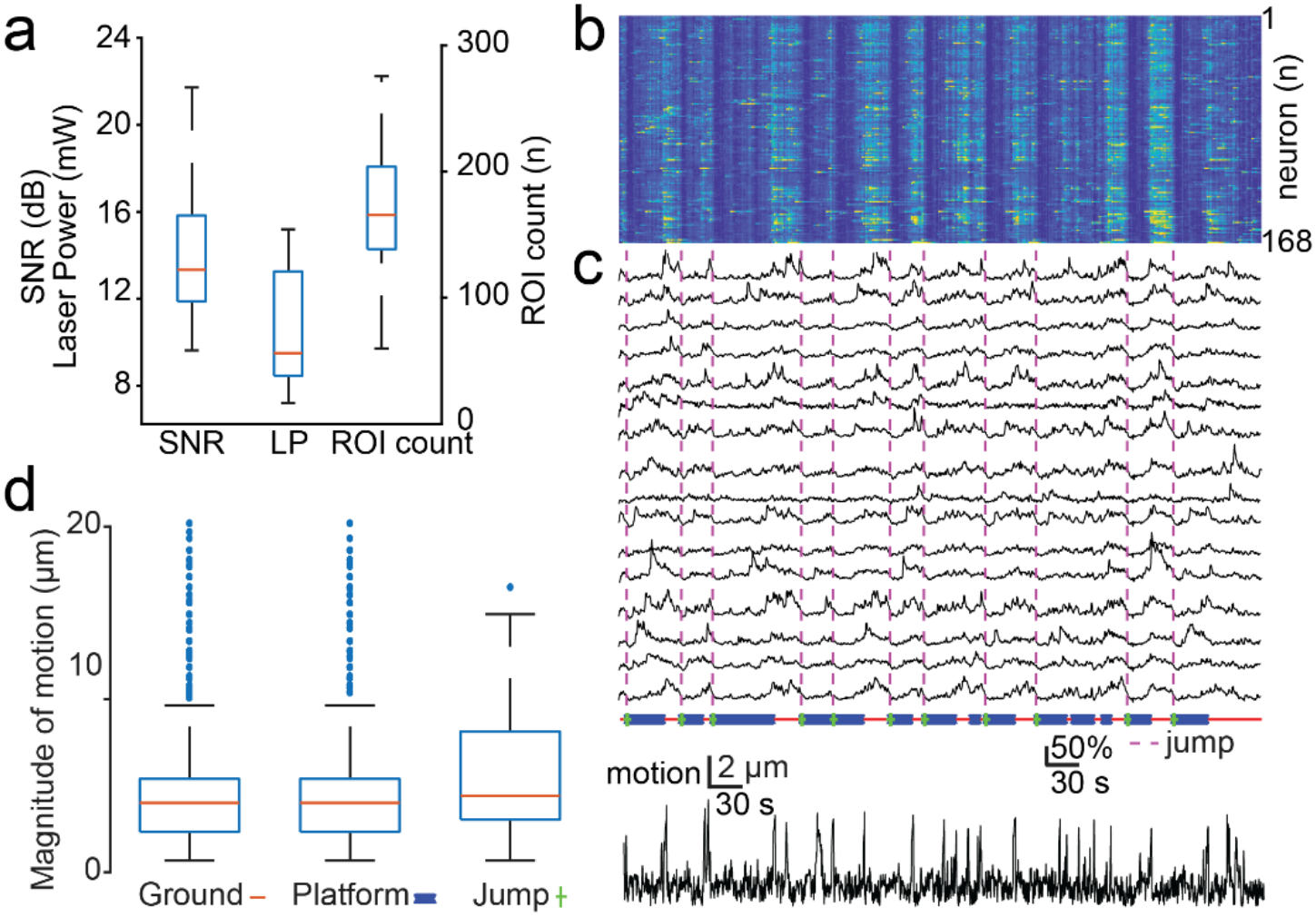
Cortical calcium activity imaging in freely-moving mice. **a**, A summary of 8 imaging sessions in 3 animals across several days. SNR per neuron distribution, laser power and ROI counts are reported. The red centerline is the median, the edges of the box are 25^th^ and 75^th^ quartiles and whisker length is 1.5 times the interquartile distance. SNR and laser power share the same numerical scale but have different units. **b**, A raster plot of the fluorescence from all labelled regions of interest from one representative imaging session. The session is 10 minutes long. Each line is one ROI. **c**, Fluorescence traces from a random selection of 20 ROIs from the same imaging session as in panel c, aligned in time with panel c. Magenta Vertical dashed lines are jumps between platforms. Below the traces, frames are labelled for stability analysis: denoting Jump (green cross), platform occupation (blue line), occupying floor (red line). On the bottom is a trace of motion correction magnitude in micrometers during the same imaging session. **d**, Magnitude of motion correction quantified for n = 2 animals, two 10 minute imaging periods per animal, separated into the same behavioral epochs as in c. Box plot encoding same as in a, with individual points being outliers.

## 4. Discussion

Recent progress in compact electronics, optics and precision additive manufacturing enabled us to design a sub-gram high performance multiphoton miniature microscope for imaging activity from cortical neuronal populations in freely moving mice. Leveraging the hollowed-out mechanical design concept [29], we could reduce the mass of a microscope design containing the most weight-efficient components currently available, without sacrificing any of its optical characteristics. It is highly possible that the parameter range of lattice-like cavities could be further extended by increasing the complexity of the production process, or improvement of the cellular design itself [38] but the current approach led already to a reduction of the density of the material used for structural elements to ∼28.5% of the original material density.

On the one hand, devices in this sub-gram weight category, using 1-photon excitation, have been designed for recording neuronal activity [39] in freely moving animals, but were severely limited by tissue scattering or low SNR and decreased optical performance [19]. On the other hand, the current approach uses refractive lens systems that enable uncompromised transmission and compact optical designs for high-performance multiphoton imaging, which in turn allow tracking of neuron identities over longitudinal imaging experiments and linking the imaging data to cell-type [40]. This, in combination with the ultralight class of devices, opens possibilities for imaging in smaller species [12,13], multi-region neuronal imaging [11,12] and applications involving head-mounted equipment [15,17].

This current approach achieves higher imaging SNRs with lower laser power than previously reported [8]. Partly this is due to the 8^th^ generation of green calcium indicators, GCaMP8s [34], but also to higher efficiency of photon collection using our previously described on-board detection system [41], producing higher data quality and reducing thermal strain on biological tissue. Higher SNR data can also support distribution of pixels over a larger imaging area and could then utilize the weight gains of a lightweight microscope to extend head-mounted imaging towards mesoscopic capabilities [42].

Existing technologies have not yet been exhausted for further miniaturization of multiphoton systems. More integration and state-of-art engineering could further reduce the weight of the system. For instance, the lattice approach can further be enhanced to lighten the mechanical support structures, the MEMS scanner could be mounted in an even smaller package and the optical system could leverage metalenses [19], aspheric lens design [43] and production advances [44] to increase the performance and make more compact head-mounted systems.

## 5. Conclusion

Here we aimed to design and manufacture a head-mounted multiphoton microscope weighing less than 1g. We achieved this by selecting weight-efficient components from previously published microscopes and used optical simulation to bridge the gaps. Additionally, we introduced lattice-like cavities in the chassis and saved more than 70% of the chassis weight reaching the sub-gram weight category. The resulting microscope’s optical performance matched the optical simulation and enabled activity from cortical neuronal populations to be imaged in freely-moving mice during complex and vigorous behaviors. This lightweight microscope design enables a modular approach to head-mounted recordings, where multiple units of microscopes, cameras or other equipment can be used simultaneously depending on the experimental requirements.

## Supporting information

Visualization 1. Overhead videography of Animal behavior during gap crossing task.

Visualization 2. Synchronized Behavior and Imaging.

## Acknowledgments

We thank Uwe Czubayko and Jeanine Klesing for expert technical help.

## Author contributions

Microscope development AK, JS. Animal preparation and training DB, DJW. Data collection AK, DB. Manuscript preparation AK, JS, DJW, and JNDK.

## Data Availability

Data underlying the results presented in this paper are not publicly available at this time but may be obtained from the authors upon reasonable request.

